# Cortical folding alters scalp EEG spectra in the developing brain

**DOI:** 10.64898/2026.11.29.770083

**Authors:** Hoshinori Kanazawa, Keiko Fujii, Akito Yoshida, Tomoaki Morioka, Yasuo Kuniyoshi

## Abstract

Scalp EEG spectra vary with age in preterm infants and are commonly interpreted as markers of neural maturation. Yet the cortex folds rapidly during the same period, potentially altering how neural activity appears at the scalp. We simulated propagating spontaneous activity on cortical templates at 28, 32, and 37 weeks of gestation and computed the resulting scalp EEG. Simulated spectra resembled public recordings from near-term infants over 1–30 Hz. With activity parameters fixed, age-related differences in cortical and head anatomy produced low-frequency power reductions comparable to those observed in public preterm EEG recordings. Manipulating folding alone, by projecting identical activity through folded and smoothed surfaces, demonstrated preferential attenuation at low frequencies, whereas cortical surface expansion and the head layers changed power similarly across frequencies. This frequency selectivity depended on local transmission and shifted with propagation speed. Power decomposition revealed reduced summation of spatially coordinated activity at low frequencies and a modest relative increase in high-frequency coordination gain. We term these effects folding-dependent spectral modulation. Scalp EEG spectra in the developing brain may therefore reflect cortical geometry as well as neural maturation.

---

In preterm infants, EEG spectra differ with postmenstrual age. Power at low frequencies is generally lower at later ages, whereas differences at higher frequencies are smaller or depend on behavioral state.^1–5^ These spectral features are used to assess brain maturation and are usually interpreted in terms of developing neural activity. During this period, the subplate reorganizes, inhibition emerges, and cortical activity becomes more continuous.^6–9^ Whole-brain models likewise describe developmental EEG spectra through changes in neural parameters, including conduction delays, coupling strength, and the balance of excitation and inhibition.^10^

Over the same weeks, the cortical surface expands and folds rapidly.^11,12^ Because the currents that generate EEG are oriented approximately normal to the cortical surface, sources on opposing sulcal walls can contribute with opposite signs at an electrode. When these sources are active together, their contributions partly cancel.^13,14^ The degree of cancellation depends on the spatial organization of activity and can therefore affect spectral shape if coordination differs across frequencies.^15,16^ The developing EEG spectrum may therefore reflect changes in both neural activity and cortical geometry (Fig. 1).

**Fig. 1.**
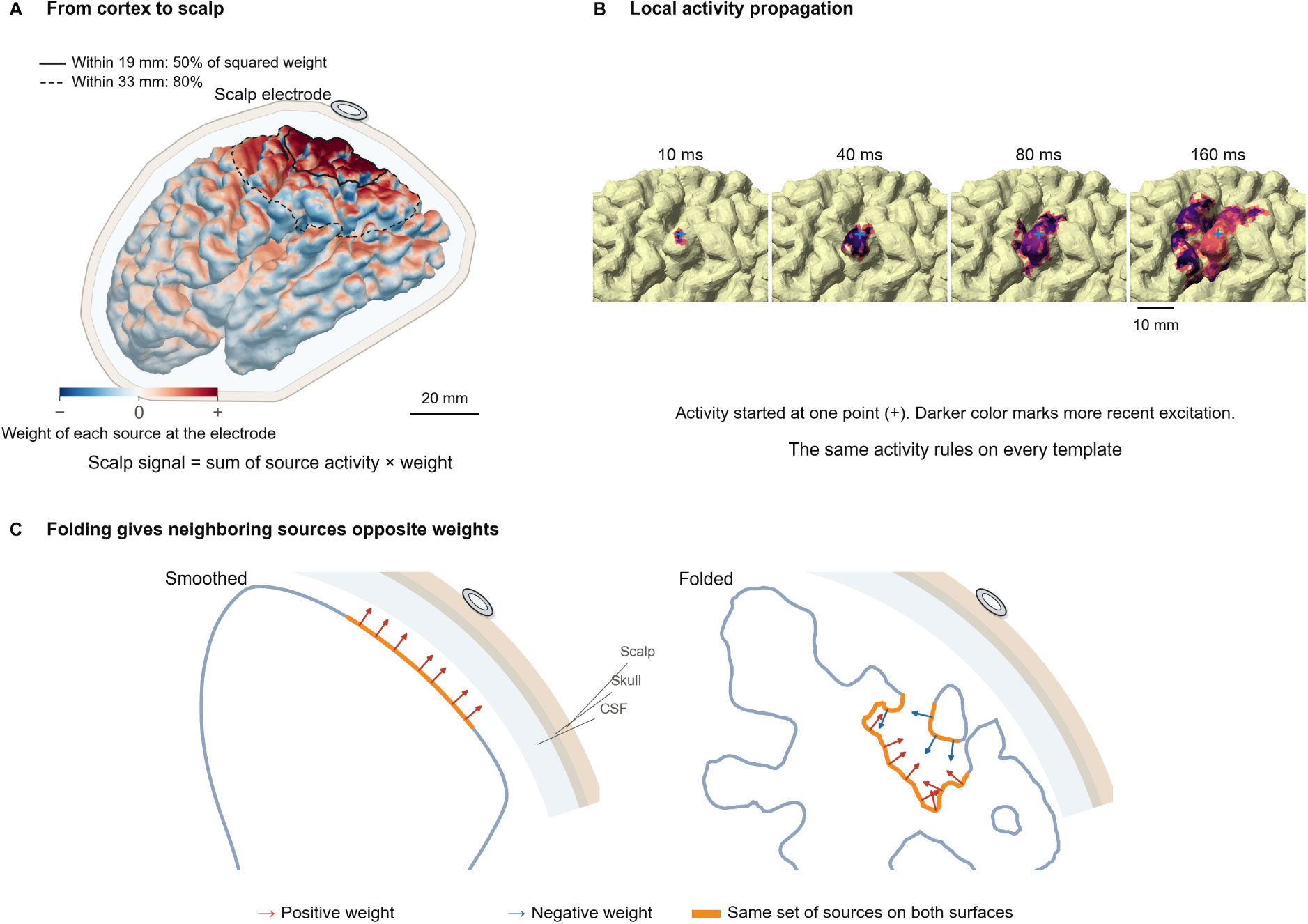
| Cortical activity and its projection to the scalp. (A) Scalp potential is a weighted sum of contributions from cortical sources. The left hemisphere of the 37-week template is shown in lateral view and colored by the signed lead-field weight of each source at one electrode, and the outline indicates the head layers schematically. Weights are largest near the electrode and change sign across sulcal walls. The electrode is the one in Fig. 9. Solid and dashed lines enclose the sources within 19 and 33 mm of the electrode, which account for 50% and 80% of the summed squared effective weight. The squared weight extends beyond these lines, so more distant sources also contribute. Color intensity scales with the square root of the absolute weight, and hue indicates its sign. (B) Four frames (10, 40, 80, and 160 ms) from a simulation with the baseline transmission and recovery parameters in which one point (cross) was excited at time zero and spontaneous activation was switched off. Color marks the time since each point was last excited, darkest for the most recent. The realization shown is the first of 20 in which activity persisted to 160 ms (16 of 20 did). The same activity rules were used on every template. (C) Coronal sections of the smoothed and folded surfaces of the 37-week template through a lateral electrode, different from that in A, with the cerebrospinal-fluid, skull, and scalp layers of the head model drawn to scale. Orange marks the same set of sources on both surfaces, those within 10 mm along the folded cortex of a point in a sulcus. Arrows show source orientations and are colored by the sign of the lead-field weight at the electrode. On the smoothed surface the weights have the same sign, whereas sources on opposing sulcal walls have weights of opposite sign. The location was chosen for illustration.

Folding and neural activity mature together, making their contributions difficult to distinguish from age associations alone. Associations between EEG maturation and the degree of folding have been reported in preterm infants,^17,18^ and age-dependent cortical modes and their scalp projections have been described in infancy.^19^ These observations leave open whether a developing cortical surface alters the measured spectrum selectively by frequency, and by how much, when the rules generating activity remain unchanged. We hypothesized that cortical folding interacts with propagating activity to shape the temporal spectrum of scalp EEG, preferentially attenuating slow components and potentially enhancing faster ones.

We combined simulations with analyses of public preterm EEG to address these questions. The model represented spontaneous activity spreading locally across the cortical surface, drawing on the spatial organization of cortical traveling activity,^20–22^ and linked this activity to scalp signals through forward modeling.^23^ We first compared the simulated spectra with near-term recordings, then compared age-related differences using common activity rules and parameters on fetal cortical templates at 28, 32, and 37 weeks. To isolate cortical shape, we projected identical activity through each folded surface and its smoothed counterpart. We then varied local transmission, separated the power associated with individual sources from that associated with their coordination, and examined how the spectral effect depended on propagation speed.

## Results

### Cortical activity and its projection to scalp EEG

We modeled spontaneous cortical activity that arises at random and spreads locally across the cortical surface (Fig. 1B). Each point of the surface was resting, excited, or refractory. A point represents a patch of cortex about 1 mm across and not a single neuron. A resting point became excited either spontaneously or, with a fixed probability, through transmission from an excited neighbor.^24,25^ We use transmission for this step between neighboring points and propagation for the resulting spread of activity across the cortex. When its contribution to the scalp signal is considered, a point is called a source. The scalp potential at each electrode was the sum of the electrical potentials generated there by all sources, which were oriented normal to the cortical surface and weighted by their lead fields (Fig. 1A).

The three activity parameters were selected from predefined values, and a common spectral weighting with fast and slow synaptic timescales^26^ was fitted, both by comparison with the spectrum of one infant recorded at 35.6 weeks, who was excluded from all other analyses (Methods). The principal power ratios and age contrasts were calculated before applying this common weighting. The baseline propagation speed was 0.2 m/s. This value is nominal, corresponding to a front that advances by one point at every time step, and speeds are given in this sense throughout. Under these conditions, activity started at a single point spread over neighboring cortex within tens of milliseconds (Fig. 1B). With spontaneous activation, activity was present at many sites across the hemisphere at any moment and moved over the cortex (Fig. 2A).

**Fig. 2.**
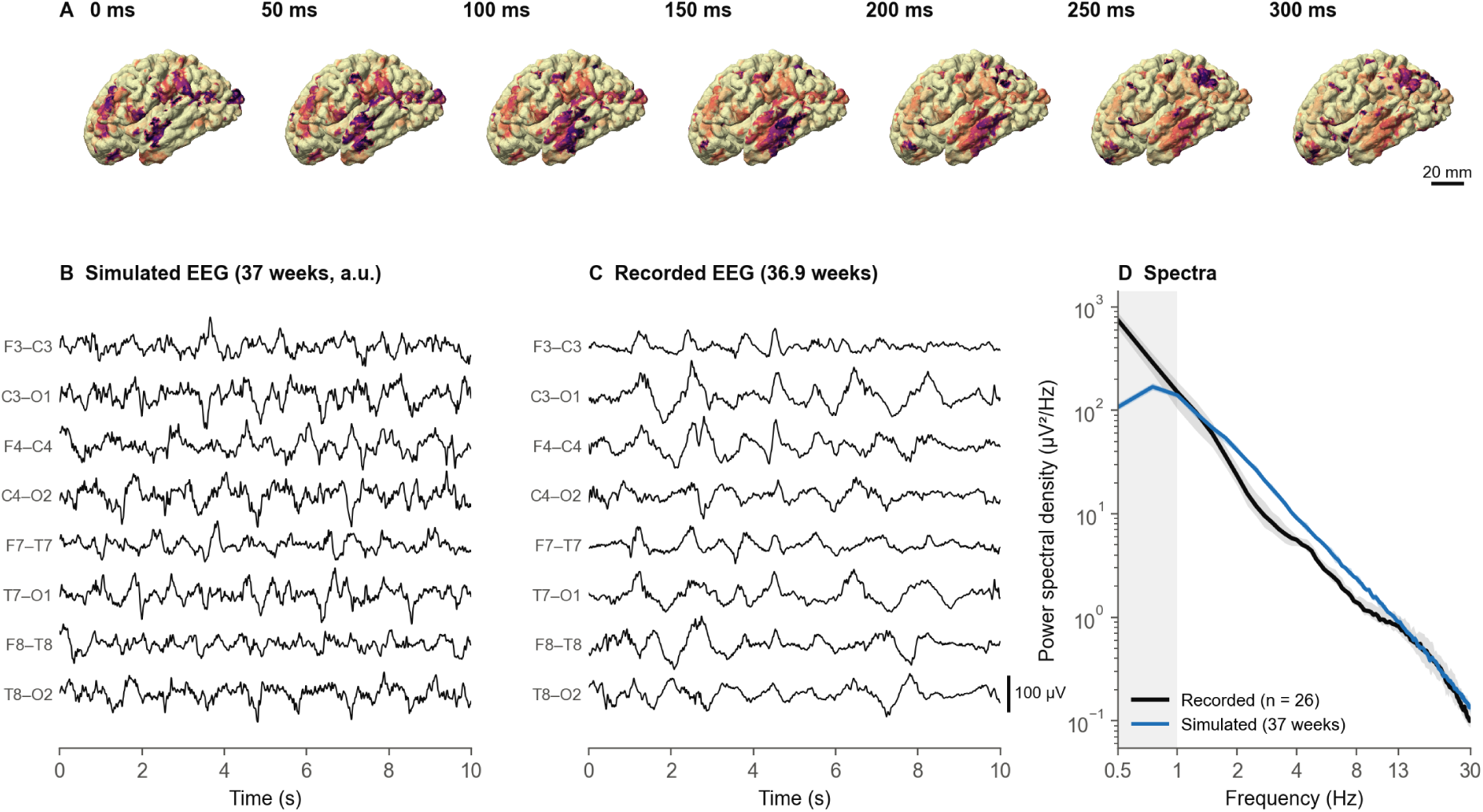
| Simulated activity and simulated and recorded scalp EEG. (A) Activity on the left hemisphere of the 37-week template at seven times, 50 ms apart, in one realization with the baseline parameters. Color marks the time since each point was last excited and fades over about 100 ms, so that dark regions are active and pale regions were recently crossed. (B) A 10-s example of the simulated scalp signal on the 37-week template, in arbitrary units. (C) A 10-s active-sleep recording from an infant with an estimated postmenstrual age of 36.9 weeks. B and C show the same eight bipolar derivations, bandpass filtered at 0.5–30 Hz for display, with vertical scales set separately. The simulation was not fitted to the illustrated infant or recording. (D) Spectra of the 37-week model (blue, geometric mean and range of five realizations) and of active-sleep recordings from 26 infants at estimated postmenstrual ages of 36.5 to <38.5 weeks (black, median and interquartile range). Spectra were summarized by their geometric mean across the eight bipolar derivations, and overall model amplitude was aligned to the recordings. Shading marks frequencies below 1 Hz, which lie outside the range used for the spectral-shape distance.

The scalp signals generated on the 37-week template are shown in Fig. 2B beside an example of near-term EEG from a separate public archive^5,27^ (Fig. 2C). We compared the spectrum of the 37-week model with active-sleep spectra from 26 infants in that archive at estimated postmenstrual ages of 36.5 to <38.5 weeks, which were not used for parameter selection (Fig. 2D). Above 1 Hz, power decreased with frequency in both, and the spectral shapes were similar. Their distance over 1–30 Hz was 1.2 dB, compared with 0.8 dB between each infant and the remaining infants. Below 1 Hz, the two differed. Recorded power continued to rise toward lower frequencies, whereas model power leveled off.

### Age-related spectral differences in the model and recordings

Activity was simulated with the same rules and parameters on fetal cortical templates at 28, 32, and 37 weeks from a normative MRI atlas,^28^ and each template was combined with head layers appropriate to its age. Model power was lower on older templates across the spectrum (Fig. 3A). In a public cross-sectional dataset of 33 preterm infants recorded at 28–36 weeks, older age was also associated with lower power below 8 Hz^29,30^ (Fig. 3B).

**Fig. 3.**
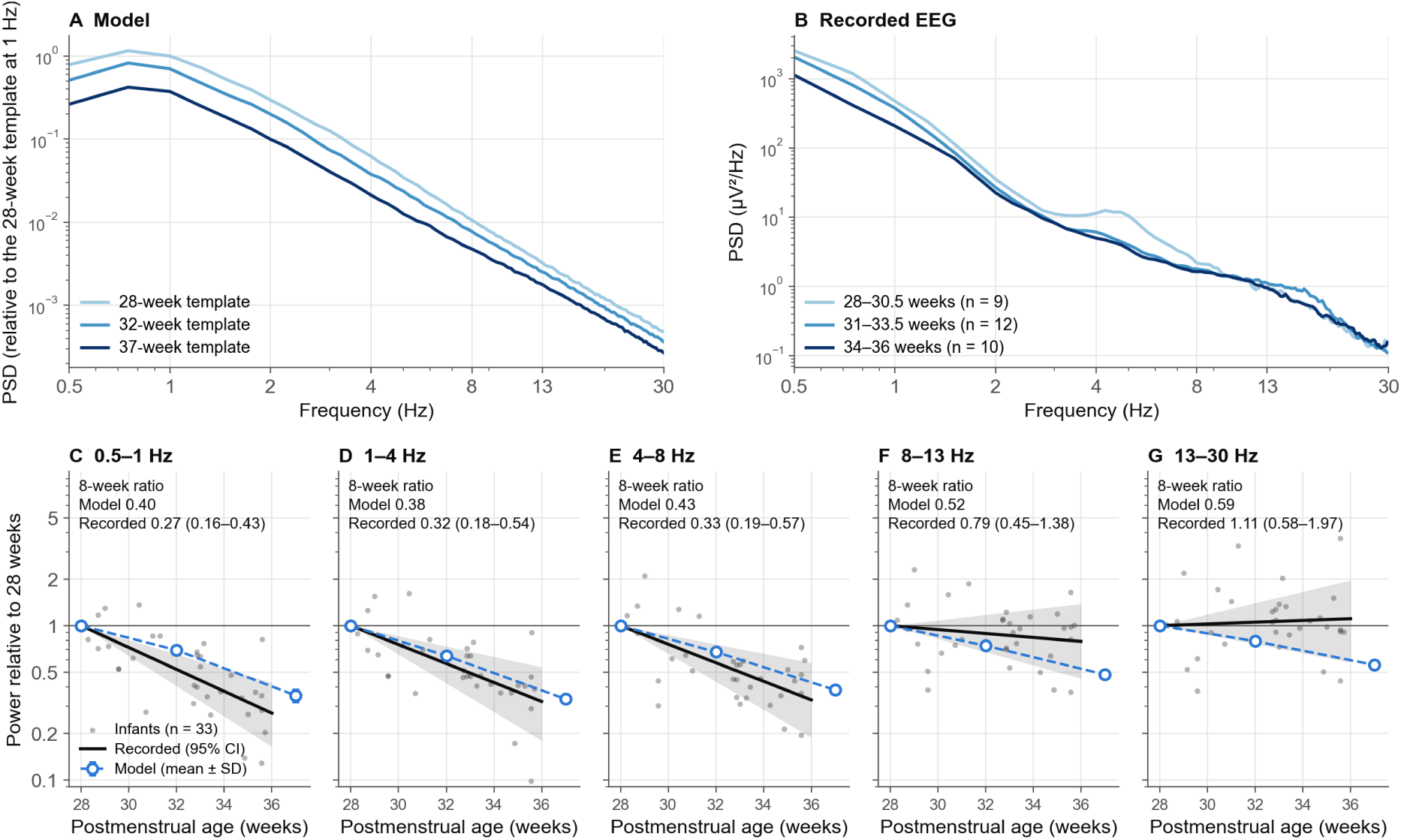
| Age-related spectral differences in simulated and recorded EEG. (A) Model spectra at the analysis electrodes for the 28-, 32-, and 37-week templates with common activity parameters and age-specific head layers. Curves are the geometric mean over ten realizations of the electrode-median spectra. All model curves are scaled by the same 28-week value at 1 Hz. (B) Median spectra in three postmenstrual-age groups from MW35Y. (C–G) Band power relative to its value at 28 weeks. Black lines and shading show the regression of recorded log band power on postmenstrual age across 33 infants with 95% bootstrap intervals, and dots show individual infants divided by the same fitted 28-week value. Blue circles show the 32- and 37-week templates relative to the 28-week template, as mean ± SD over ten realizations, without conversion to an eight-week interval. The recorded value at 36 weeks equals the eight-week ratio given in the text. The 37-week model point lies beyond the displayed 28–36-week recorded regression and is not a same-age confidence-interval comparison. Values in each panel give the eight-week power ratio of the model and of the recordings with its 95% bootstrap interval.

We then compared the relation between age and power in each frequency band, expressed as the power ratio for an eight-week difference in age, which we call the age contrast (Fig. 3 C–G). Below 8 Hz, power declined with age in both the model and the recordings, and each model ratio lay within the 95% bootstrap interval of the recorded ratio (model and recordings, 0.40 and 0.27 at 0.5–1 Hz, 0.38 and 0.32 at 1–4 Hz, and 0.43 and 0.33 at 4–8 Hz). Above 8 Hz, model power also declined, whereas the recorded ratios were not distinguishable from one (0.52 and 0.79 at 8–13 Hz, and 0.59 and 1.11 at 13–30 Hz). In addition, over central and parietal electrodes, the recorded 8–30 Hz age slopes were positive where the model predicted a decline. The model therefore reproduced the direction and approximate magnitude of the low-frequency age association, while showing less frequency dependence than the recordings.

### Cortical folding attenuates low frequencies selectively

The modeled age contrast combines three anatomical differences between templates, namely cortical folding, cortical surface expansion, and the head layers. To isolate the contribution of cortical shape, we projected each realization of activity through the folded surface and through a smoothed counterpart with the same vertices (Fig. 1C and Fig. 4A). The primary comparison retained the folded-surface area weights in both projections, so that corresponding vertices carried the same dipole moment. The two projections therefore differed only in the positions and orientations of the sources.

**Fig. 4.**
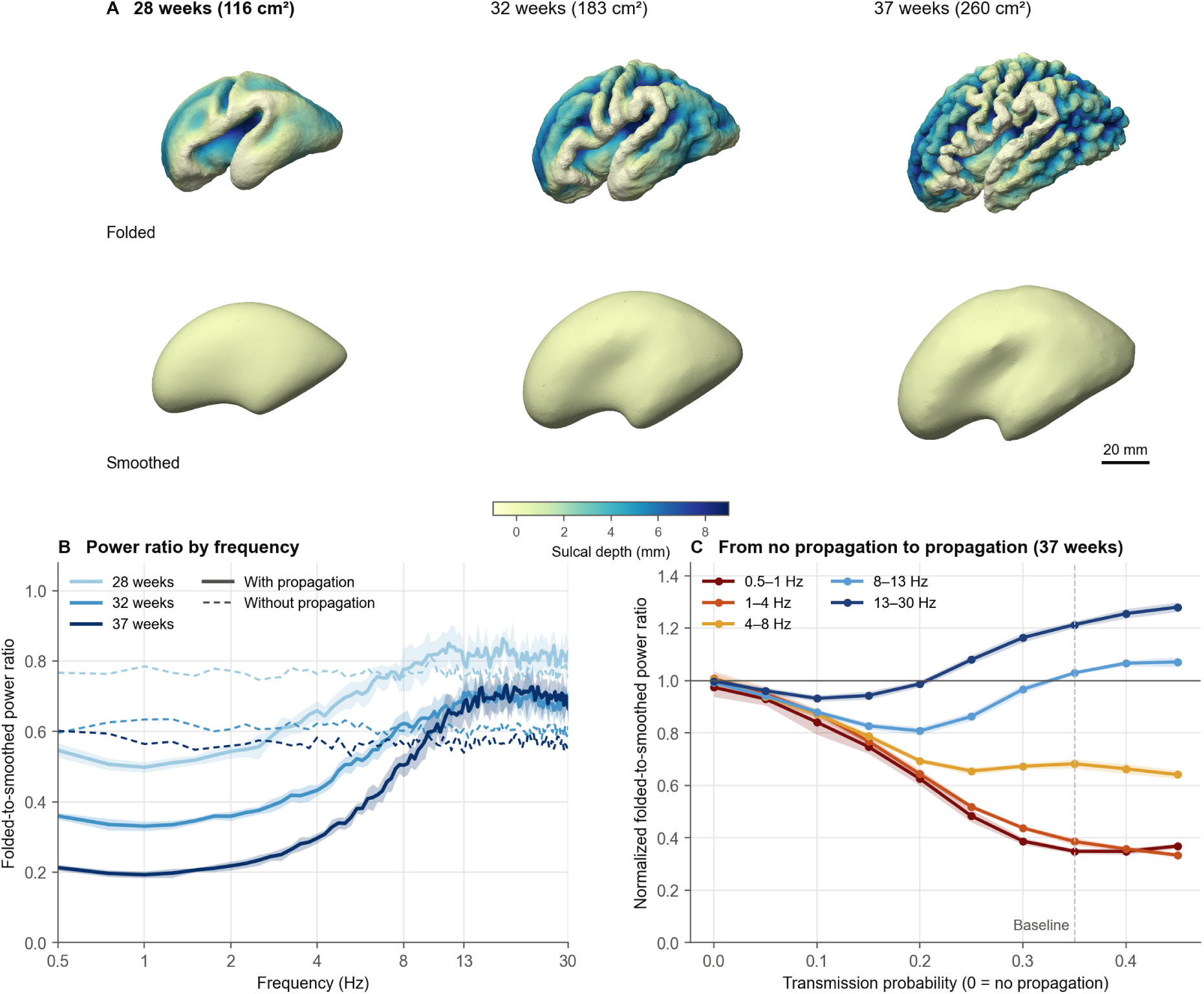
| Folding attenuates slow components selectively when activity propagates. (A) Left hemispheres of the 28-, 32-, and 37-week templates, colored by sulcal depth, and their smoothed counterparts with corresponding vertices. (B) Folded-to-smoothed power ratio as a function of frequency for the three templates. Solid lines and shading show the mean ± SD over 10 realizations of the electrode median of the ratio at each frequency. Dashed lines show the same ratio without propagation (mean of 10 realizations). (C) Folded-to-smoothed power ratio on the 37-week template divided at each electrode by *R*(0), the ratio expected for independent sources with equal autospectra, as transmission probability was raised from zero. Electrode medians were calculated within each realization and frequency band. Lines and shading show their mean ± SD over 10 realizations, and the vertical dashed line marks the baseline.

Folding changed scalp power substantially, and the change depended on frequency (Fig. 4B). It lowered power at all frequencies, strongly at low frequencies and less above 8 Hz (folded-to-smoothed power ratio on the 37-week template, 0.20 at 1–4 Hz, 0.35 at 4–8 Hz, 0.54 at 8–13 Hz, and 0.63 at 13–30 Hz). The low-frequency attenuation was stronger on older templates (1–4 Hz ratio, 0.57, 0.35, and 0.20 at 28, 32, and 37 weeks), whereas the high-frequency ratio changed little after 32 weeks (13–30 Hz ratio, 0.90, 0.62, and 0.63).

When the contrast was separated into the contributions of folding, surface expansion, and head layers, the folding factor accounted for most of the difference between the low- and high-frequency contrasts, and the smaller frequency dependence of the other factors partly offset it. To test sensitivity to spontaneous input as the cortex grows, we reduced the spontaneous rate per point in inverse proportion to cortical area. The modeled contrast remained similar over 1–30 Hz (0.41 at 1–4 Hz and 0.54 at 13–30 Hz), whereas the 0.5–1 Hz ratio changed from 0.40 to 0.61. The fraction of excited points at 37 weeks also changed little (0.29% to 0.26%).

### Selective attenuation emerges when activity propagates

Cancellation between sources depends on how their activity is coordinated across the cortex.^13–16^ We therefore tested how local transmission affected the frequency dependence of the folding effect. When transmission to neighbors was stopped and each point was active independently, the folded-to-smoothed ratio was nearly flat across frequencies (dashed lines in Fig. 4B). In a separate set of three realizations, the ratio was likewise nearly the same in all five frequency bands (0.75–0.77, 0.57–0.62, and 0.55–0.58 at 28, 32, and 37 weeks). In this independent-source condition, folding lowered scalp power by a similar factor at all frequencies.

The same dependence on propagation appeared in a much simpler geometry. On sheets carrying regular sulci, the folded-to-flat power ratio with propagation was lower at 1–4 Hz than at 13–30 Hz for every number of sulci examined (0.16–0.36 compared with 0.29–0.73). Without propagation, the two bands were similar (0.26–0.66 and 0.27–0.65, single realizations). The frequency dependence therefore does not rely on particular features of the fetal templates.

The dependence on frequency emerged gradually as transmission was introduced (Fig. 4C). With the spontaneous rate held at its baseline value, we raised the transmission probability from 0 to 0.45 in steps of 0.05 on the 37-week template. At each electrode, we divided the power ratio by *R*(0), the ratio expected for independent sources with equal autospectra. A normalized ratio of one means that the power ratio equals this reference, which does not imply that either surface lacks coordinated activity. Without transmission, the normalized ratios were close to one in all bands (0.97–1.01). As transmission increased, the low-frequency ratio fell and the high-frequency ratio rose above one (at the baseline probability of 0.35, 0.39 at 1–4 Hz and 1.21 at 13–30 Hz). The high-frequency ratio first exceeded one at a probability of 0.25 (means of 10 realizations). Increasing local transmission strengthened low-frequency attenuation, while the high-frequency power ratio rose above the independent-source reference.

### Spatial organization of activity and source cancellation

To identify how coordinated activity produces this frequency dependence, we separated scalp power into two parts^31^ (Methods). The first, independent-source power, is the power expected if sources retained their individual spectra but varied independently. The second, the coordination gain, is the factor by which the total power differs from this reference, *G* = *P/P*^ind^. It measures how much the coordination of activity among sources adds to or removes from the scalp signal, and a gain above one means that coordinated contributions add on balance. The folded-to-smoothed ratio of independent-source power was nearly constant across frequency (0.54–0.55 on the 37-week template, Fig. 5A). The frequency dependence therefore lay in the gain.

**Fig. 5.**
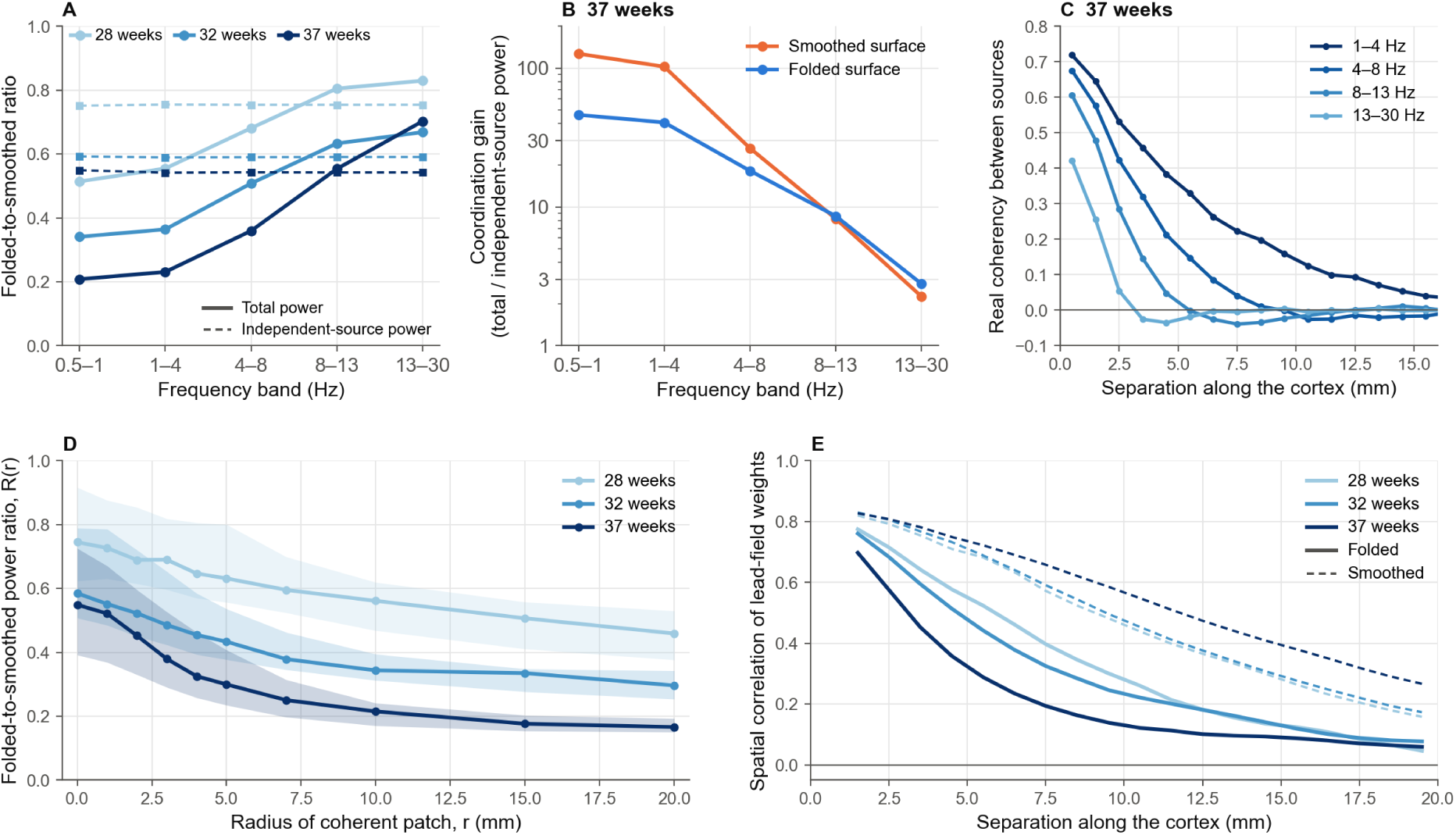
| Spatial organization of activity and source cancellation. (A) Folded-to-smoothed ratio of total scalp power (solid lines) and of independent-source power (dashed lines) by frequency band. (B) Coordination gain, the ratio of total to independent-source power, on the folded and smoothed surfaces of the 37-week template. (C) Real part of the coherency between sources as a function of their separation on the clustered surface graph, by frequency band, on the 37-week template. (D) Folded-to-smoothed power ratio *R*(*r*) for activity assumed coherent within graph radius *r*, shown as the median and interquartile range over electrodes. (E) Uncentered spatial autocorrelation of lead-field weights on the folded (solid) and smoothed (dashed) surfaces. Values in A and B are medians over electrodes of per-electrode ratios calculated after averaging power over 3 realizations.

Folding strongly reduced the low-frequency summation of coordinated activity. On the smoothed surface, coordination raised low-frequency power about a hundredfold above the independent-source reference, and folding removed more than half of this summation (1–4 Hz gain at 37 weeks, about 103 on the smoothed surface and 41 on the folded surface, Fig. 5B). We call the folded-to-smoothed ratio of the gains the gain ratio. A gain ratio below or above one indicates lower or higher coordination gain on the folded surface, respectively. The reduction strengthened across templates (gain ratio at 1–4 Hz, 0.69, 0.59, and 0.38 at 28, 32, and 37 weeks) and was present over each lobe. At higher frequencies, gains were smaller and slightly higher on the folded surface.

The gain values depend on the activity points used to define the independent-source reference. Changing point spacing altered the gains substantially but had little effect on their folded-to-smoothed ratios in the conditions examined (at 0.75 and 1.5 mm, gains differed about threefold, while gain ratios were 0.40 at 1–4 Hz for both and 1.25 and 1.22 at 13–30 Hz). This sensitivity analysis used an approximate independent-source reference.

To understand why the gain differed across frequencies, we examined how far activity was shared along the cortex, using the real part of the coherency between pairs of sources. This quantity is positive when two sources tend to be active in phase and negative when they tend to be active in opposite phase. Low-frequency components remained coordinated over longer distances than high-frequency components. At 37 weeks, the real part of source coherency remained positive over several millimeters at 1–4 Hz but reached zero within about 3 mm at 13–30 Hz (1–4 Hz values of 0.33 at 5.5 mm and 0.13 at 10.5 mm, Fig. 5C). The profile was similar on the 28-week template (1–4 Hz value of 0.32 at 5.5 mm).

Folding attenuated activity more strongly when it was shared over a wider area. For activity assumed coherent within a radius *r* along the cortex, the folded-to-smoothed power ratio *R*(*r*) decreased with radius on all templates (at 37 weeks, from 0.55 at *r* = 0 to 0.21 at *r* = 10 mm, Fig. 5D). Over comparable distances, neighboring lead-field weights became less alike as folding advanced (uncentered spatial autocorrelation at 5.5 mm, 0.52, 0.44, and 0.29 on the folded surfaces at 28, 32, and 37 weeks, compared with 0.68–0.72 on the smoothed surfaces, Fig. 5E). When electrodes from the three templates were analyzed together, measures of local morphology such as sulcal depth correlated with attenuation, but the correlations were not consistent among the electrodes of a single template.

The strength of attenuation also depended on how source strength was assigned. Preferential attenuation of low-frequency coordination remained when each projection used its own surface-area weights (definition B), rather than the folded-surface weights used in both projections in the primary comparison (definition A). The gain ratio was slightly higher under definition B, while the overall power ratios changed more substantially (37-week 1–4 Hz gain ratio, 0.46 under B and 0.38 under A).

### Propagation speed shifts the transition in coordination gain

Folding increased the coordination gain at high frequencies. The gain was modestly higher on the folded surface at all three ages (13–30 Hz medians on folded and smoothed surfaces, 2.5 and 2.2 at 28 weeks, 2.6 and 2.3 at 32 weeks, and 2.8 and 2.3 at 37 weeks). The gain ratio crossed one near 8–10 Hz and exceeded one at almost every electrode (13–30 Hz ratios of 1.08, 1.15, and 1.24, Fig. 6C, and counts of 43/45, 46/46, and 44/44 electrodes, Fig. 6D). A higher gain does not by itself mean higher total power. Total power is the product of the gain and the independent-source power, and the latter depends on how source strength is assigned to the two surfaces. Under definition A, reduced independent-source power outweighed the gain increase, leaving total 13–30 Hz power lower at most electrodes (independent-source ratio at 37 weeks, 0.54). Under definition B, the smoothed surface carried less total source strength. The independent-source ratio then exceeded one, and total high-frequency power was higher on the folded surface (37-week 13–30 Hz power ratio, 1.93).

**Fig. 6.**
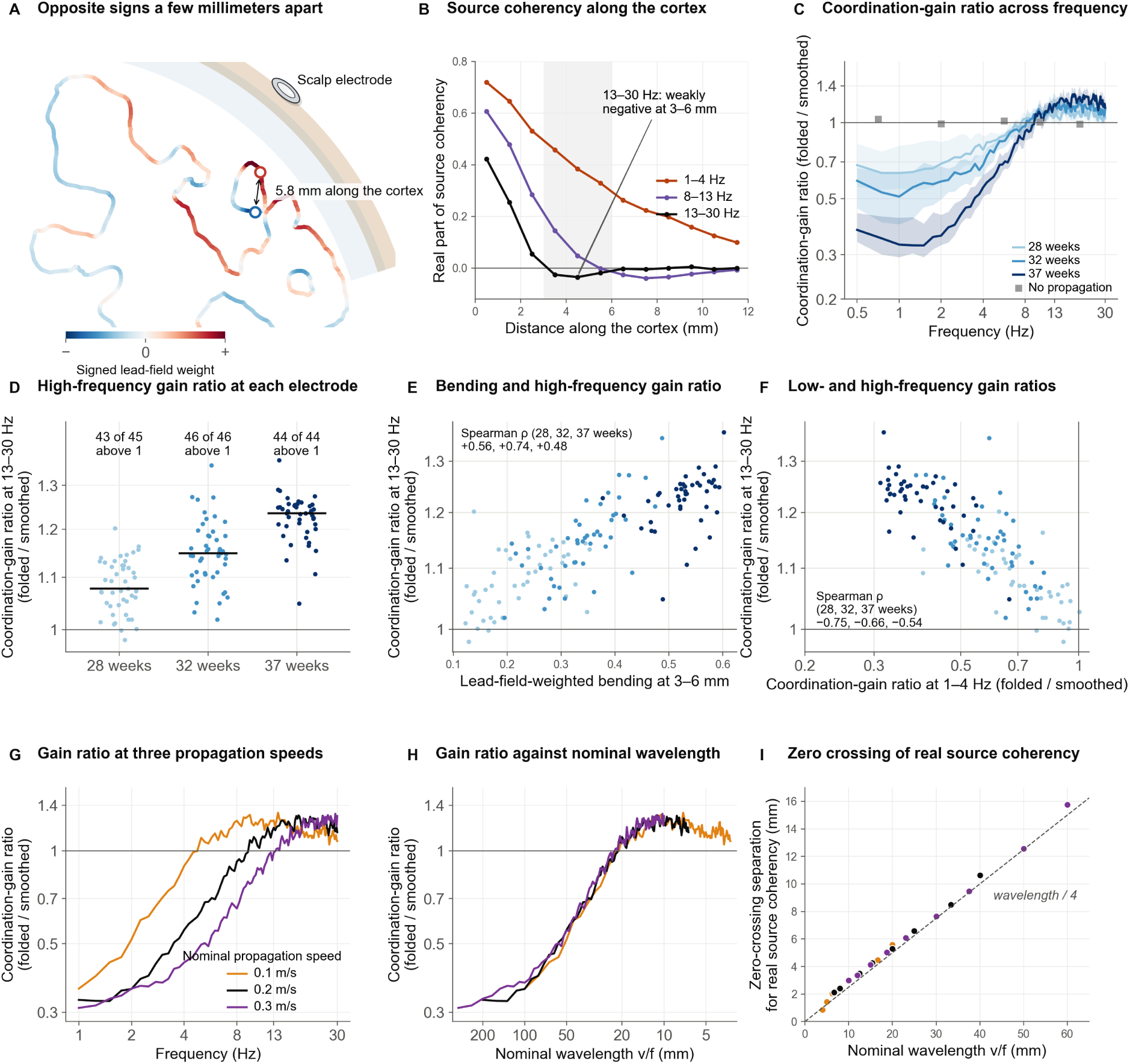
| Propagation speed and the frequency dependence of coordination gain. (A) Coronal section of the folded 37-week template through the electrode in Fig. 1C, colored by the signed lead-field weight. The marked sources have opposite weights and are 5.8 mm apart along the cortex. The illustrative pair was selected for the largest summed absolute weights among opposite-sign pairs separated by 3–6 mm in the section. (B) Real part of source coherency against distance on the clustered surface graph at 37 weeks. Shading marks 3–6 mm. For a source pair with opposite projection weights, positive real coherency gives a negative cross-source power term, and negative real coherency gives a positive term. These signs do not establish exact phase differences. (C) Folded-to-smoothed coordination-gain ratio, shown as the median and interquartile range over electrodes after averaging power over 3 realizations. Gray squares show the nonpropagating control at 37 weeks as the folded-to-smoothed power ratio divided by *R*(0), an equal-autospectrum reference, in each band. (D) The 13–30 Hz gain ratio at each electrode on the three templates. Bars show medians, and points are jittered horizontally. (E) The 13–30 Hz gain ratio against mean cortical bending over 3–6 mm, weighted by the squared effective lead-field weight. (F) The 13–30 Hz gain ratio against the 1–4 Hz gain ratio. In E and F, points are electrodes, and correlations are descriptive Spearman coefficients within templates. (G) Median gain ratio over electrodes on the 37-week template at nominal propagation speeds of 0.1, 0.2, and 0.3 m/s, shown over 1–30 Hz. (H) The same ratios against nominal wavelength, defined as speed divided by frequency. (I) First zero crossing of the distance-averaged real source coherency against nominal wavelength, at target frequencies from 5–30 Hz. The 26 estimable crossings are shown. The dashed line marks one quarter of the nominal wavelength. This panel describes the spatial organization of activity and does not independently measure a sulcal period. The curves in C, G, and H and the points in D–F compare coordination gains, not total power.

Opposite projection signs can produce addition as well as cancellation, as illustrated for an idealized traveling wave in Fig. 7. At 13–30 Hz, the real part of source coherency was weakly negative at separations of 3–6 mm (minimum of −0.035 on the 37-week template, Fig. 6B). Sources at these separations could have lead-field weights of opposite sign on the folded surface (Fig. 6A). Negative real coherency combined with opposite weights gives a positive cross-source power term, allowing the pair to contribute constructively to scalp power. The sign of the high-frequency cross-source term was therefore consistent with the hypothesized constructive contribution, whereas low-frequency coherency remained positive over these distances (Fig. 5C).

**Fig. 7.**
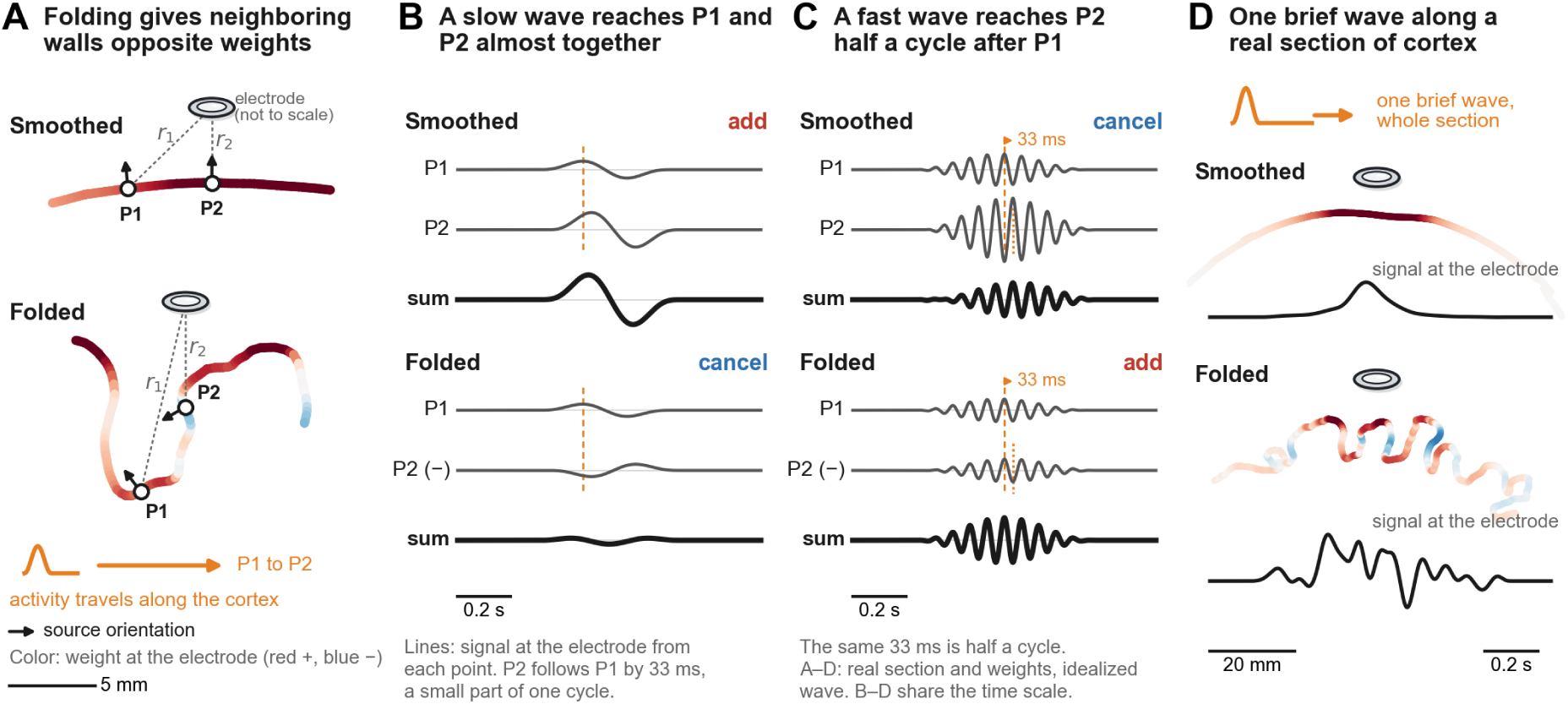
| Idealized illustration of how folding and propagation shape the scalp signal. (A) Close-up of a section of the smoothed and folded surfaces of the 37-week template beneath one electrode, colored by the signed lead-field weight. Arrows show source orientations at two points, P1 and P2, 6.5 mm apart along the cortex. The electrode is drawn schematically above P2, and *r*_1_ and *r*_2_ mark its distances to P1 and P2 (not to scale). Their weights have opposite signs and nearly equal size on the folded surface and the same sign on the smoothed surface. (B) A slow wave (one cycle at 2 Hz) traveling from P1 to P2 at 0.2 m/s. Thin lines show the signal that each point contributes at the electrode, its activity multiplied by its weight, and thick lines show their sum. P2 follows P1 by 33 ms. (C) The same for a fast wave packet (ten cycles at 15 Hz), for which this delay is half a cycle. On the folded surface, the negative weight of P2, marked (−), inverts its contribution, so the delayed contribution of P2 aligns with that of P1. (D) Signal at the electrode when one brief wave lasting 0.1 s crosses the whole section at 0.2 m/s, for the smoothed and folded surfaces. The section and weights are those of the head model. The traveling waves are idealized and are not outputs of the activity model, in which activity spreads in many directions and the corresponding effects are smaller (Figs. 5 and 6). B, C, and D share one time scale. In B and C, the two surfaces share one vertical scale, so add and cancel describe how the two contributions combine on each surface.

The high-frequency gain increase was related to local bending and to low-frequency attenuation within the model. Across electrodes, the 13–30 Hz gain ratio was larger where the contributing cortex bent more strongly over 3–6 mm (Spearman correlations of 0.56, 0.74, and 0.48 within the 28-, 32-, and 37-week templates, Fig. 6E). Electrodes with larger high-frequency gain ratios also had smaller low-frequency ratios (correlations of −0.75, −0.66, and −0.54, Fig. 6F). These comparisons describe exploratory relations among local geometry and spectral effects within the model.

We examined how propagation speed affected the frequency dependence of folding. Repeating the decomposition at slower and faster speeds shifted the transition to higher frequencies as speed increased (at 37 weeks, the median gain ratio first exceeded one at 5.0, 9.5, and 13.5 Hz for 0.1, 0.2, and 0.3 m/s, Fig. 6G). The curves approximately aligned when plotted against nominal wavelength, calculated as speed divided by frequency (wavelengths of 20–22 mm at the crossings, Fig. 6H). The first zero crossing of the real part of source coherency also followed this spatial scale, lying close to one quarter of the nominal wavelength (within 1 mm for estimable crossings at target frequencies from 5–30 Hz, Fig. 6I). These shifts were consistent with a dependence on the spatial scale of propagating activity. Speed was varied through the time step, which also changed excitation duration, so part of this scaling follows from the model’s construction. At each speed, the median total power ratio at 13–30 Hz remained below one.

### Activity parameters alter the strength and frequency range of attenuation

Finally, we examined how spontaneous activation and propagation speed affected the strength and frequency range of attenuation on the 37-week template. More frequent spontaneous activation weakened low-frequency attenuation, bringing the folded-to-smoothed power ratio closer to the nonpropagating control (1–4 Hz ratio increased from 0.18 to 0.43 as the spontaneous rate rose from 0.001 to 1 s^−1^). Faster propagation extended attenuation to higher frequencies while leaving the low-frequency ratio nearly unchanged (from 0.1 to 0.3 m/s, the 1–4 Hz ratio remained near 0.2, while the 4–8 Hz ratio fell from 0.55 to 0.27 and the 8–13 Hz ratio from 0.64 to 0.40).

Changes in head-layer thickness or conductivity, by comparison, altered power by nearly the same factor across bands. Increasing the cerebrospinal-fluid layer from its 28-week to its 37-week thickness reduced power across bands (1–4 Hz ratio, 0.55).

### Modeled contributions to the age contrast

We compared the contributions of cortical folding, surface expansion, and the head layers to the modeled age contrast at 1–4 and 13–30 Hz under definition A (Fig. 8). The effect of folding was separated into its independent-source and coordination-gain components. The independent-source component was nearly the same in the two bands (eight-week ratios of 0.74 and 0.75), whereas the coordination-gain component differed between them (0.58 at 1–4 Hz and 1.13 at 13–30 Hz). Surface expansion raised power by similar factors in the two bands (1.87 and 1.74), and the head layers lowered it (0.52 and 0.48). These factors were summarized in separate analyses and do not constitute an exact decomposition of the age contrast.

**Fig. 8.**
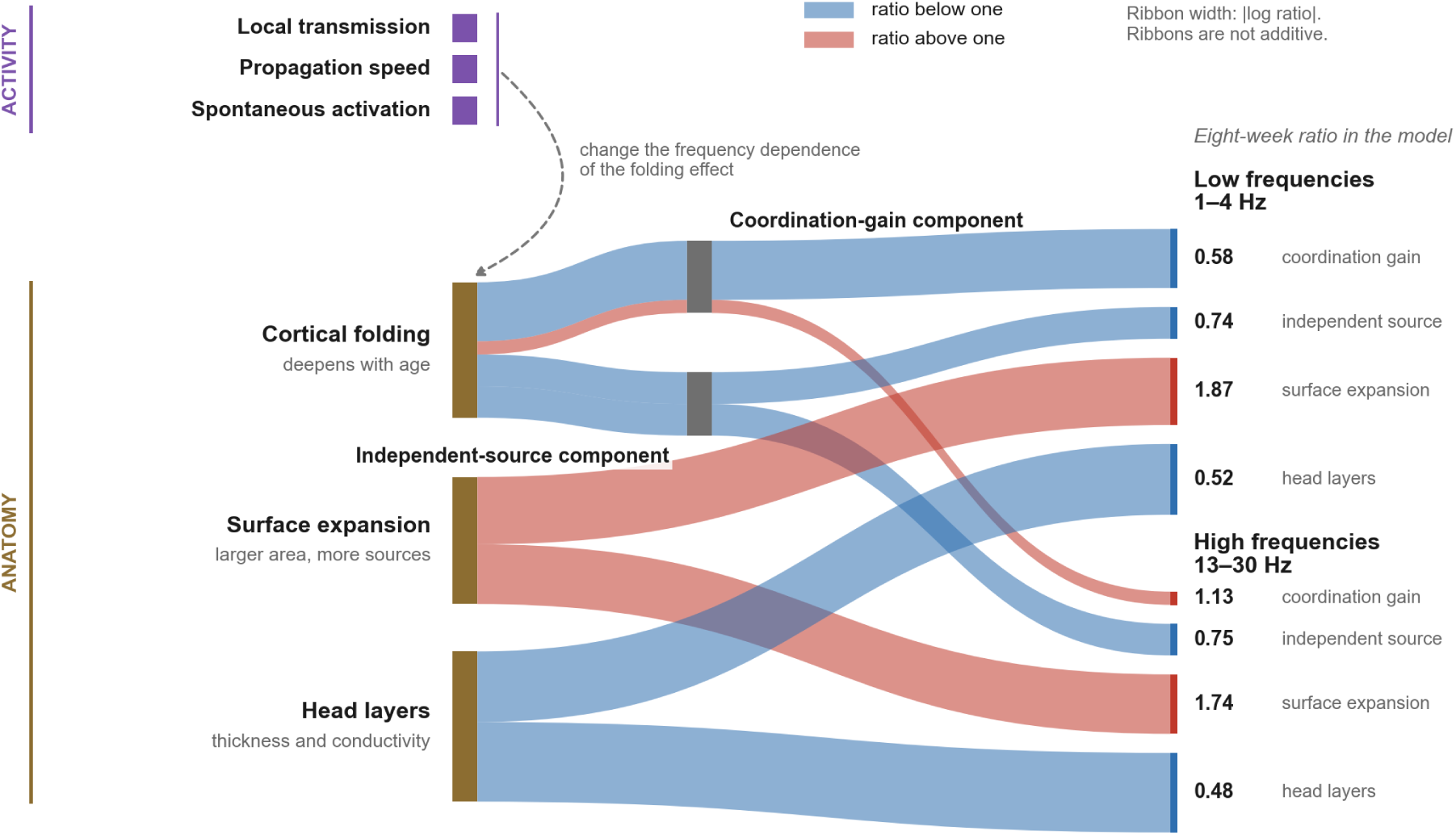
| Modeled influences on age-related differences in scalp EEG power. Summary of how cortical folding, surface expansion, and the head layers acted on scalp EEG power in the model at low (1–4 Hz) and high (13–30 Hz) frequencies. Each value is a modeled ratio between the 37- and 28-week templates, converted to an eight-week age contrast, under the primary source-strength convention (definition A). The effect of folding is shown as two components. The independent-source component is the change in the folded-to-smoothed ratio of independent-source power, and the coordination-gain component is the change in the folded-to-smoothed gain ratio. The coordination-gain component differed between the bands, whereas surface expansion and the head layers, which were calculated as contrasts of total power, had similar effects in both. Ribbon width is proportional to the absolute logarithm of the ratio. Blue marks ratios below one and red marks ratios above one. A ratio above one for the coordination-gain component indicates a relative increase in gain and not an increase in total high-frequency power. The ribbons are not conserved flows of power, and their widths do not represent additive or independently estimated contributions to the total age contrast. The factors were summarized in separate analyses (Methods). The head-layer values are medians of electrode-wise ratios. The product of the factors exceeded the primary age contrast by 10% at 1–4 Hz and by 18% at 13–30 Hz. The dashed arrow marks the activity conditions that changed the frequency dependence of the folding effect in separate simulations. These conditions were held fixed across ages in the primary comparison.

## Discussion

Cortical folding altered the scalp EEG spectrum in a frequency-dependent manner while the rules generating activity were held fixed. The model reproduced the broad spectral shape of near-term EEG, and differences in cortical and head anatomy across templates produced a low-frequency difference similar in size to the age association in preterm recordings. Projecting identical activity through folded and smoothed surfaces demonstrated that folding preferentially attenuated low-frequency power. This frequency dependence emerged with local transmission. Relative to independently active sources, folding weakened low-frequency summation and modestly strengthened high-frequency summation, and the transition shifted with propagation speed. Cortical geometry can therefore contribute to developmental differences in scalp spectra even when the local rules generating activity remain unchanged.

Figure 7 illustrates the proposed mechanism in idealized form. On a section of the 37-week template, two neighboring points 6.5 mm apart along the cortex project to the electrode with weights of nearly equal size and opposite sign, whereas both weights are positive on the smoothed surface (Fig. 7A). For a wave traveling along the section at 0.2 m/s, activity reaches the second point 33 ms after the first. This delay is a small part of a slow cycle, so the two contributions cancel on the folded surface and add on the smoothed surface (Fig. 7B). For a component near 15 Hz, the same delay is half a cycle and the relation reverses (Fig. 7C). A faster wave turns a given cortical distance into a shorter delay, which accounts for the shift of the transition with propagation speed (Fig. 6G). These panels assume one wave moving in one direction at a fixed speed. In the simulations, activity spread in many directions with variable delays, and the corresponding effects were smaller.

Figure 8 summarizes how the modeled factors acted on the age contrast. Its frequency dependence arose mainly from the coordination-gain component of folding, that is, from the interaction of cortical folding with the spatial coordination of activity. Surface expansion and the head layers mainly changed the level of power, by similar factors at low and high frequencies. Figure 9 places these results in a single view, in which the scalp spectrum reflects both the dynamics of cortical activity and the geometry through which that activity is projected. Cortical geometry sets the signed weights with which sources reach each electrode, and the dynamics of activity set how sources are coordinated in space and time. Slow components were coordinated over wider areas of cortex, where weights of opposite sign cancel more strongly on the folded surface (Fig. 5C and D). Stopping local transmission removed the frequency dependence of the folding effect (Fig. 4B and C), propagation speed moved its frequency range (Fig. 6G), and spontaneous activation changed its strength. Folding thus reshapes the spectrum without creating frequencies that are absent from the source activity. Figure 9 is conceptual and assigns neither independent causal effects nor quantitative contributions to the factors.

**Fig. 9.**
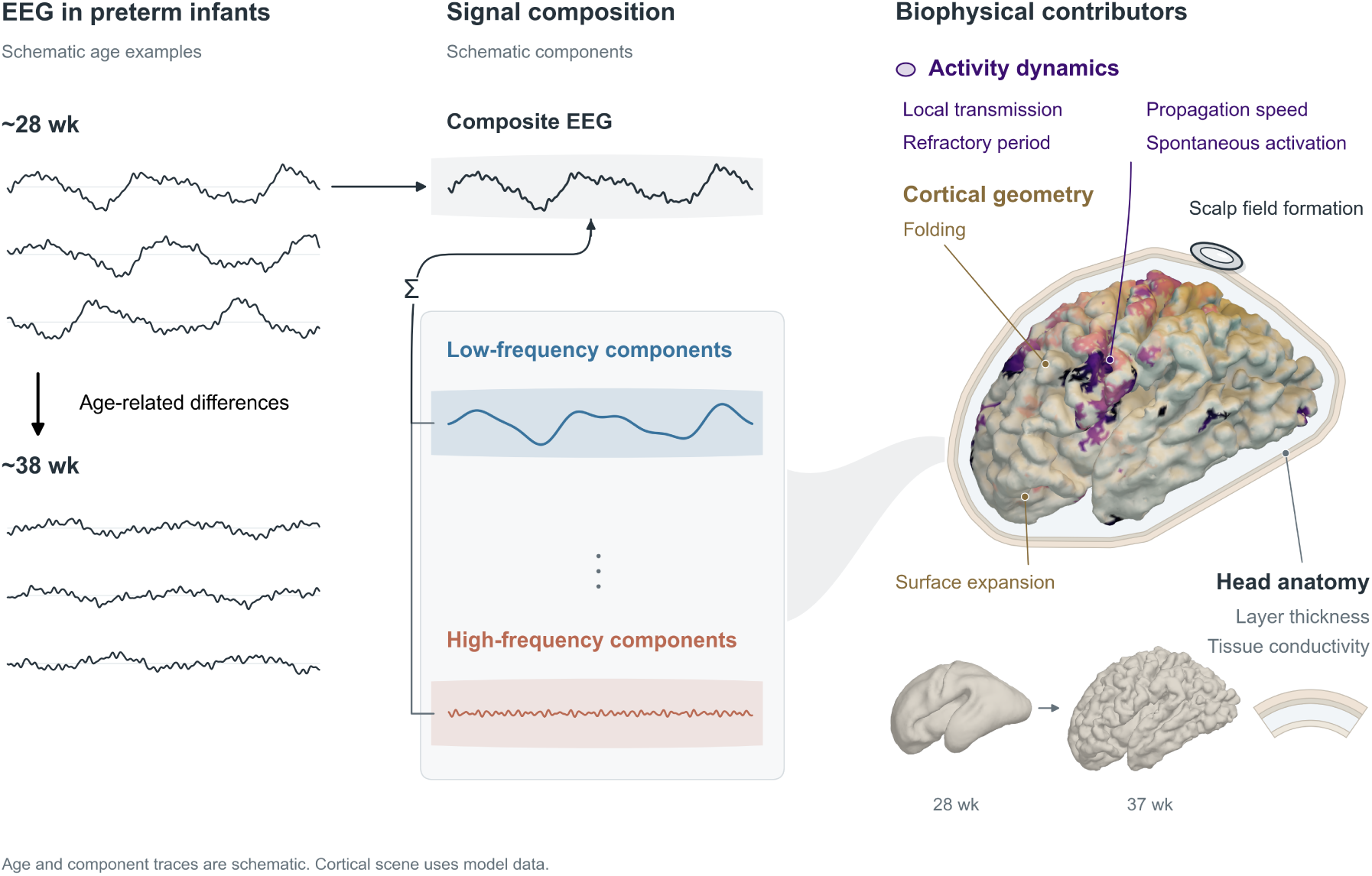
| Conceptual synthesis of anatomical and activity-dependent influences on scalp EEG. Schematic illustration linking age-related differences in preterm scalp EEG to its spectral components and to the underlying biophysical factors. Left, schematic EEG traces at about 28 and 38 weeks. Middle, one of these traces shown as a composite of low-frequency and high-frequency components, with intermediate bands indicated by the ellipsis. The traces and components are schematic and are neither recordings nor longitudinal time series. Blue and red identify the two frequency ranges and do not indicate that power in a range must fall or rise. Right, the biophysical contributors. Cortical folding changes the positions and orientations of current sources and therefore how their activity contributes to the potential at the scalp. These geometric effects interact with the spatiotemporal organization of activity, which in the model was shaped by local transmission, propagation speed, refractory period, and spontaneous activation. Low-frequency components coordinated over wide areas of cortex are more susceptible to cancellation between opposing sulcal walls, whereas faster components can add under particular spatial and temporal relations, although a higher coordination gain does not imply a uniform increase in total power. Cortical surface expansion changes the number and distribution of modeled sources, which are grouped activity points and not individual neurons, and the thickness and conductivity of the head layers affect volume conduction. All factors act through the common projection and summation of source activity at the electrode. The cortex is the 37-week template colored by the contributions of its points to the electrode shown, with the two colors marking opposite signs. Simulated activity at one time step is shown as in Fig. 2A, darkest where points were most recently excited. The small cortices are the 28- and 37-week templates at a common scale. The diagram presents a conceptual interpretation and does not assign independent causal contributions to the observed age differences.

Cancellation of extended, synchronous sources on folded cortex is established,^13,14^ and the spatial extent of coordinated activity has been linked to spectral scaling in EEG and MEG.^15,16^ Spatial filtering by the head can shape temporal spectra when the spatial organization of cortical activity depends on frequency,^15,34^ and gyral structure has been related to the spatial spectra of simulated scalp fields.^35^ Hindriks et al. showed that the relation between wavelengths of traveling activity and cortical folding can attenuate or reinforce scalp alpha oscillations.^22^ Earlier simulations also examined traveling activity on folded cortex,^32^ including its relation to the temporal profiles of EEG and MEG.^33^ These studies concerned adult cortex. On fetal templates, selective low-frequency attenuation arose from folding and required local transmission, whereas surface expansion and the head layers changed power similarly across frequencies. The developmental comparison complements models attributing developmental spectra to changing neural parameters.^10^ We refer to the frequency-dependent effects of this interaction during early brain development as *folding-dependent spectral modulation*.

These results matter for interpreting age-related EEG differences in preterm infants, in whom spectral features are used to assess brain maturation.^1–5^ A low-frequency difference similar in size to that in the recordings arose from cortical and head anatomy while the activity parameters were held fixed, and the age contrast was preserved over 1–30 Hz when spontaneous input was reduced as cortical area increased. Spectral measures used to follow maturation may therefore include an anatomical component. Age-related differences in scalp spectra can thus reflect changes in how cortical activity is observed at the scalp as well as changes in the activity itself. Neural activity also matures over this period. The transition from discontinuous to continuous activity, for example, occurs in rodents, whose cortex does not fold.^36^ Folding is therefore a potential contributor to developmental EEG differences alongside neural maturation, with a particularly strong effect at low frequencies in this model. The correspondence with the recordings does not determine how much of the recorded difference is anatomical, because the recordings compare different infants and the model compares three population templates. Biagioni et al. found that the association between cortical folding and the maximum interburst interval was accounted for by postmenstrual age,^17^ illustrating the difficulty of separating anatomy from functional maturation in observational data.

The model did not capture all features of the recordings. The frequency dependence of the modeled age contrast was weaker than in the recordings, and over central and parietal electrodes the recorded high-frequency age slopes were positive while the model predicted lower power. Fast somatosensory responses in preterm infants are confined to somatotopically specific central regions,^29^ and studies differ in the scalp regions where spectral maturation is most evident.^1–3^ Local maturation of activity may contribute to these regional differences, alongside individual anatomy and recording conditions.

The scope of these conclusions is set by the activity model and by the head model. The activity model represents local excitation and recovery phenomenologically and does not include spontaneous activity transients, subplate dynamics,^8,9,37^ or long-range connections. The frequency range affected by folding followed the propagation speed, which has not been measured in the preterm cortex. The templates are population averages at three ages, and the head was approximated by locally fitted concentric spheres without sutures or fontanels, with layer values that were partly extrapolated or assumed.^38–40^ The gain ratio describes the relative effect of source coordination on each surface and not an amplification from source to scalp. It was robust to the treatment of sources near the sphere boundaries (37-week gain ratios of 0.36–0.41 at 1–4 Hz and 1.19–1.24 at 13–30 Hz) and remained under the alternative source-strength convention, whereas the level of the total-power ratio varied with both. Whether total high-frequency power is lower or higher on the folded surface is therefore not fixed by the model, and in other settings the distance of sources from the electrodes can outweigh cancellation in determining amplitude.^41^

Separating cortical activity from its projection to the scalp suggests a way to make developmental EEG measures more specific to neural activity. If cortical geometry were taken into account, for example through forward models built from MRI acquired during clinical care, the anatomical component of a spectral measure could be estimated and separated from changes in the activity itself. Structural MRI and EEG from the same infants could test whether greater folding is associated with lower low-frequency power after accounting for postmenstrual age, behavioral state, and postnatal experience, and thereby show how far the geometric effect described here accounts for differences among infants.

The spectrum recorded at the scalp is shaped by cortical activity and by the geometry through which that activity is observed, and during the preterm period both are changing. Developmental EEG has usually been read as a record of maturing neural activity. The present results indicate that the folding of the cortex also leaves its mark on the spectrum, selectively at low frequencies and in a manner that depends on how activity propagates. Treating anatomy and activity as joint determinants of the scalp signal offers a framework for interpreting spectral differences across early development and for linking structural imaging with EEG in studies of the preterm brain.

## Methods

### Cortical surfaces

Pial and white-matter surfaces were reconstructed with FreeSurfer from the 28-, 32-, and 37-week templates of a normative fetal MRI atlas,^28^ and the surface midway between them was used as the source layer. Its area in the left hemisphere was 116, 183, and 260 cm^2^ at the three ages. The smoothed counterpart was generated by 4,000 iterations of Laplacian smoothing of the same mesh (*λ* = 0.5), followed by uniform rescaling about the centroid using the mean of the folded-to-smoothed extent ratios along the three coordinate axes. This preserved vertex correspondence and mesh connectivity. For simulation, mesh vertices within each 1-mm Cartesian voxel were grouped into one activity point, giving 31,776 points with a mean of 6 neighbors at 37 weeks. Vertices in the same group shared one activity time course. Vertices with opposing orientations were rarely grouped together. The length of the area-weighted mean unit normal within a point was below 0.5 at 0.1–0.3% of points across templates. Sources were confined to the left hemisphere, except in the comparisons at recording electrodes. The simplified surfaces were sheets with a horizontal extent of 200 mm, sampled at about 1 mm along the surface, carrying one, two, three, four, six, or eight parallel sulci in each of two orthogonal directions. The sulci had a raised-cosine profile 12 mm deep and 4 mm wide and were spaced 20 mm apart. The flat counterpart projected the same vertices vertically onto a plane.

### Activity model

Each point was resting, excited, or refractory. Time advanced in 5-ms steps. A point *i* that was resting at step *t* became excited at step *t* + 1 with probability

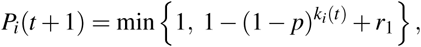

where *k_i_*(*t*) is the number of neighbors of the point that were excited at step *t*, *p* = 0.35 is the transmission probability, and *r*_1_ = 5 × 10^−5^ per step is the probability of spontaneous activation, equivalent to 0.01 s^−1^ per point. An excited point became refractory at the next step and recovered with probability 0.01 per step, which gives a mean refractory period of 500 ms. With 1-mm spacing and 5-ms steps the nominal propagation speed is 0.2 m/s. Other nominal speeds were obtained by changing the time step, and with it the sampling interval, while keeping *p* and the spontaneous and recovery rates per unit time fixed. Because excitation lasted one time step, its duration also changed. In the control without propagation, *p* was set to zero and the spontaneous rate was raised to 0.2 s^−1^ per point. The scalp signal at electrode *e* was the weighted sum over activity points

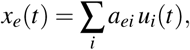

where *u_i_*(*t*) is one when point *i* is excited and zero otherwise, and *a_ei_* is the effective lead-field weight of the point, defined below. For comparison with EEG spectra, model power was multiplied by a common frequency-dependent weight K(f), comprising fast and slow components with weights of 0.02 and 0.98.

The baseline was set with the 5-ms step by comparison with one infant recorded at 35.6 weeks, whose spectrum was closest to the median spectrum of the 11 infants recorded at 34–36 weeks, and this infant was excluded from all other analyses. Twelve predefined combinations of p ∈ {0.25, 0.30, 0.35}, spontaneous rates of 0.01 or 0.1 s^−1^, and mean refractory periods of 200 or 500 ms were simulated on the 37-week template. For each condition, the mixture weight and time constants of the spectral weighting were fitted to the spectrum of this infant. We selected the condition with the smallest spectral-shape distance using an idealized nine-electrode montage with eight bipolar derivations. The same condition was selected when the spectrum of any of the other ten infants, or their median spectrum, was used instead. Speeds of 0.1 and 0.3 m/s were examined as alternatives. An earlier model in this research program simulated scalp EEG from a spiking network,^42^ whereas the present construction represents activity at a coarser scale.

### Head model and lead fields

For each electrode on the cortical templates, a sphere was fitted by least squares to points on the convex hull of both hemispheres within 40 mm of the electrode, following the local approximation of overlapping-sphere models,^43^ and the electrode was placed on the outermost of four concentric layers representing brain, cerebrospinal fluid, skull, and scalp, with conductivities of 0.33, 1.79, *σ*_skull_, and 0.43 S/m. The potential of each dipole was calculated from the series solution for this geometry,^44^ truncated at 150 Legendre terms and checked against the closed-form solution for a homogeneous sphere. Doubling the number of terms changed the effective lead-field weights by less than 0.001% at every analysis electrode. Potentials are relative to their mean over the outer sphere. At 28, 32, and 37 weeks, the cerebrospinal-fluid layer was 1.9, 2.4, and 3.4 mm thick, based on ultrasound measurements of the subarachnoid space.^45^ Skull thickness was 0.6, 0.8, and 1.05 mm, scalp thickness 1.2, 1.4, and 1.75 mm, and *σ*_skull_ 0.10, 0.08, and 0.058 S/m, which were extrapolated or assumed. Sources within 0.5 mm of, or outside, a local brain-sphere boundary were moved radially to 0.5 mm inside it, retaining their cortical orientations. Across templates, the relocated sources carried a median over electrodes of 7% of the summed squared lead-field weights on the folded surfaces and 20–29% on the smoothed surfaces, with a weighted mean displacement of 2–3 mm. Sensitivity to this treatment was examined by projecting the same activity, with the three realizations of the decomposition, after relocating these sources to 0.1 or 2.0 mm inside the boundary or omitting them from the projection for that electrode. If the sphere fitted within 40 mm did not have a radius between 20 and 150 mm, the fit was repeated within 70 mm. Folded-to-smoothed comparisons at all ages used the 28-week layers, so that they differed only in the cortical surface, and age contrasts and the comparison with near-term recordings used the layers of each age. Analysis electrodes were 45, 46, and 44 positions distributed evenly over the lateral aspect of the left hemisphere at 28, 32, and 37 weeks. For the simplified surfaces, potentials were calculated for a homogeneous unbounded medium at three electrodes 10 mm above the sheet and 20 mm apart.

The effective lead-field weight of an activity point was the sum of the area-weighted vertex contributions within its voxel. Under definition A, folded-surface vertex areas were used for both projections, retaining the scalar dipole moments at corresponding vertices. Under definition B, the smoothed projection used smoothed-surface areas, fixing moment per unit area. Because the area change varies across the surface, the change in the independent-source ratio between definitions is not simply the square of the overall area ratio.

### Spectra and power ratios

Cross-spectra were estimated from 4-s Hann windows with 50% overlap after an initial 5 s were discarded. Bands were 0.5–1, 1–4, 4–8, 8–13, and 13–30 Hz. For the principal folded-to-smoothed ratios and age contrasts (Fig. 3 C–G), power was summed within each band, the median was taken over electrodes for each projection, and the ratio of these medians was averaged over 10 realizations of 120 s each, including the initial 5 s. Band sums for these comparisons were calculated before applying K(f). The curves in Fig. 4B summarize electrode medians of per-electrode frequency-specific ratios and can differ from the band values. Simplified surfaces (160 s), the parameter changes (120 s), and the morphology analysis (240 s) used single realizations. Comparisons at recording electrodes used 5 realizations, and the nonpropagating band control, the decomposition, and the coherency analyses used 3. The nonpropagating curves in Fig. 4B, the transmission-probability scan (Fig. 4C), and the area-scaled spontaneous-rate comparison used 10 realizations. The point-spacing comparison used 3. These four analyses used 120 s of activity after the initial 5 s. For the principal simulations, the mean of the full post-discard time series was removed before windowing. In the decomposition and these four analyses, each window was demeaned before tapering.

Ratios on the simplified surfaces are the median over three electrodes at each frequency, averaged within bands. Spectral-shape distance was the weighted SD of the difference between spectra in decibels over 1–30 Hz, with equal weight per logarithmic frequency interval, removing any difference in overall amplitude. The positive 1/f exponent was the negative slope of a linear fit of log power on log frequency over 1–20 Hz. Results are reported for all five bands. Bands include their lower boundary and exclude their upper boundary. With exact 4-s windows, the 0.5–1 Hz band contains only two frequency bins, 0.50 and 0.75 Hz, and is more sensitive to slow artifacts than higher-frequency bands.

### Public EEG

Age associations were evaluated in recordings accompanying a tactile-stimulation study of 35 preterm infants at 28.3–35.7 weeks of postmenstrual age, each recorded in one session at 2 kHz with Fz as the reference.^29,30^ After removing channels flagged for exclusion in the archive, we analyzed 4-s windows with 50% overlap that began at least 4 s after the preceding stimulus and ended by the next. Each window was linearly detrended and tapered with a Hann window, without additional filtering for spectral estimation. Trains were included if at least five windows met these timing criteria and the amplitude criteria and at least six of eight bipolar derivations were available. Cross-spectra were averaged over retained windows within each train, and bipolar spectra were summarized by their geometric mean across derivations. Train spectra were then combined for each infant by a geometric mean weighted by the number of retained windows, without stratification by sleep state. This left 34 infants, of whom the infant used for parameter selection was excluded, leaving 33. The descriptive age groups of 28–30.5, 31–33.5, and 34–36 weeks contained 9, 12, and 10 infants, with median ages of 29.1, 32.9, and 35.4 weeks. Two infants fell between groups. Band power was obtained by summing each infant’s spectrum within the band. Its natural logarithm was regressed on postmenstrual age, and the slope was converted to a ratio for an eight-week difference. The 95% intervals were percentile intervals from 1,000 bootstrap resamples of infants. In Fig. 3 C–G, the regression line and each infant’s band power were divided by the fitted value at 28 weeks.

For the regional comparison, we used the 24 infants with all 18 channels, re-referenced each window to the common average, and regressed the log band power of each electrode on postmenstrual age. This regional analysis used 2,000 bootstrap resamples of infants. The lobe of each electrode was the lobe with the largest cortical area within 20 mm on the 37-week template, using the Desikan–Killiany parcellation supplied with the atlas and the standard grouping into frontal, parietal, temporal, and occipital lobes. The same rule assigned the analysis electrodes on each template to lobes.

The near-term comparison used active-sleep recordings from an archive of 118 neonates, sampled at 2 kHz and stored as 12-s epochs with up to 18 channels.^5,27^ Postmenstrual age was estimated as gestational age at birth, rounded to the nearest whole week in the archive, plus postnatal age in days divided by seven. We included 26 infants with estimated ages of 36.5 to <38.5 weeks, at least ten retained windows, and at least six of the eight bipolar derivations. Windows were taken within epochs and processed using the same detrending, taper, and amplitude criteria. Cross-spectra were averaged over retained windows for each infant, and bipolar spectra were summarized by their geometric mean across derivations.

For this comparison and the model age contrast at the recording montage, both hemispheres were simulated. Electrode directions from the archive were mapped to the atlas head to construct a corresponding 18-electrode montage, from which the same eight bipolar derivations were formed. For the model, band power was summed for each derivation before the geometric mean across derivations was taken.

### Age contrast of the model

The ratio of power between the folded 37-week and 28-week templates, each with its age-specific head layers, was raised to the 8/9 power to express an eight-week contrast. Before averaging across realizations, this contrast was partitioned into three factors. The folding factor compared the folded-to-smoothed ratios at 37 and 28 weeks. The surface-expansion factor compared the smoothed projections of activity generated separately on the two templates, using 28-week head layers. The head-layer factor compared the folded 37-week template with 37-week and 28-week layers. Each component ratio was raised to the 8/9 power. Their product equals the full contrast within each realization. Under definition A, the partition was made within each of ten realizations and then averaged. Under definition B, the folding and surface-expansion factors were computed once from band power averaged over the three realizations of the decomposition, and the head-layer factor and the full contrast are those of the primary analysis.

To test sensitivity to spontaneous input as the cortical surface expands, we repeated the age comparison after multiplying the spontaneous rate per point at 32 and 37 weeks by the ratio of the 28-week cortical area to the area of that template (10 realizations). This approximately stabilized nominal total spontaneous input. It did not fix realized spontaneous activation, activity generated by propagation, or source strength.

### Decomposition of scalp power

In the power decomposition, source *i* denotes a simulation point formed by grouping mesh vertices within a 1-mm Cartesian voxel. Vertices in the same group share one activity time course. The effective lead-field weight is *a_ei_* = ∑*_v_*_∈*i*_ *m_v_L_ev_*, where *m_v_* is the assigned vertex area and *L_ev_* is the potential per unit dipole moment. With source cross-spectra *S_ij_*(*f*),

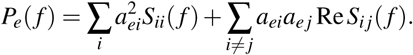

The first sum defines the independent-source reference *P_e_*^ind^. It is the expected power after independent phase randomization across simulation points, with each point’s autospectrum retained. The coordination gain is *G_e_* = *P_e_/P_e_*^ind^ = 1 + *P_e_*^cross^*/P_e_*^ind^. A value of one indicates no net contribution from cross-point terms. Contributions of vertices within a point remain combined in this reference.

Power estimates were averaged over three realizations before forming band-power ratios and gains at each electrode. The reported summaries are medians over electrodes. Gains and gain ratios were summarized separately, so the ratio of median gains need not equal the median gain ratio. These differ from the principal band ratios, which were calculated as ratios of electrode medians within each realization and then averaged over ten realizations.

### Coherency, coherent patches, and morphology

For each of 40 randomly chosen sources per template, one partner was drawn at random in each 1-mm bin of distance up to 20 mm, which gave about 800 pairs. The real part of each cross-spectrum was divided by the square root of the product of the two autospectra, then averaged within distance bins and frequency bands. Distances were approximated by shortest paths on the clustered surface graph. For the coherent-patch calculation, the signed lead-field weights were summed over all points within distance *r* of each point, the sum was squared and divided by the number of points in the patch, and the result was averaged over points. *R*(*r*) is the ratio of this quantity between the folded and smoothed weights for the same patches, computed for every analysis electrode. The uncentered spatial autocorrelation of lead-field weights is the mean product of the weights of pairs of points in 1-mm distance bins, divided by the mean squared weight. *R*(*r*) and the simulations use the same lead fields, and their correspondence is not an independent test. Morphology was summarized within a Euclidean radius of 25 mm around the corresponding point on the cortical convex hull beneath each electrode. Depth was the displacement from each folded vertex to its corresponding smoothed vertex, projected onto the normal of the smoothed surface. We computed its area-weighted mean and SD, the folded-to-smoothed area ratio, and the magnitude of the area-weighted mean normal. For the high-frequency analysis (Fig. 6), local bending at each simulation point was the mean of 1 − **n***_i_* · **n** *_j_* over points *j* at graph distances of 3–6 mm, where **n** is the unit normal of a point. For each electrode it was averaged over points with weights proportional to the squared effective lead-field weight. Gain ratios at each electrode were those of the decomposition, and descriptive Spearman correlations were computed within templates. The transmission scan in Fig. 4C and the nonpropagating control in Fig. 6C use the folded-to-smoothed power ratio divided by R(0), the independent-source ratio under equal autospectra. With equal source autospectra, this normalized ratio equals the folded-to-smoothed gain ratio. When autospectra differ among points, it need not equal the exact gain ratio. A normalized ratio of one indicates agreement with the reference and does not establish that either surface has no coordinated activity.

### Activity-point spacing

We assessed sensitivity of the decomposition on the 37-week template at point spacings of 0.75, 1.0, and 1.5 mm. The update interval was scaled with nominal point spacing, and the spontaneous rate per point and unit time with its square to approximately preserve the rate per unit area. Independent-source power was approximated from the mean autospectrum of 300 sampled activity points. This comparison varied the discretization and excitation duration together, and the rounded window lengths produced slightly different frequency grids. The density of the original meshes was 5.8 vertices per mm^2^ at both 28 and 37 weeks.

### Mechanism illustration and factor summary

Figure 7 used a section of the 37-week template in a plane containing the axis of one lateral electrode, chosen for illustration, with the lead-field weights of the head model interpolated along the section. P2 was a local extremum of negative weight beneath the electrode, and P1 was the point 4–8 mm before it along the cortex whose positive weight was closest in size. Activity at each point was a Hann-windowed sinusoid delayed by path length divided by 0.2 m/s, with one cycle at 2 Hz or ten cycles at the frequency for which the delay between the points was half a cycle. For Fig. 7D, a Hann pulse lasting 0.1 s traveled along the whole section, and the electrode signal was the sum over the section of weight times activity. Figure 9 is a conceptual illustration. The cortex is the left hemisphere of the 37-week template in lateral view, colored by the lead-field weights of one electrode under the 37-week head layers. Activity at one time step of a simulation with the primary parameters is colored as in Fig. 2A by the time since each point was last excited. In Fig. 1A, sources were added in order of distance from the electrode until they accounted for 50% or 80% of the summed squared effective weight. The head layers are drawn with the thicknesses of the 37-week model, and the 28- and 37-week templates are shown at a common scale. The traces in the left and middle columns are sums of sinusoids drawn for illustration at a common scale, and they were obtained from neither recordings nor simulations. In Fig. 8, each factor is the modeled power ratio of the 37-week relative to the 28-week template, converted to an eight-week interval as for the age contrast. The independent-source and coordination-gain components are electrode medians of the independent-source ratio and the gain ratio from the three-realization decomposition. The surface-expansion and head-layer factors were taken from the ten-realization primary simulations, following the factor definitions given above for the age contrast, with the head-layer factor summarized as the median of per-electrode ratios. The factors were summarized separately and were not intended as an exact partition of the primary age contrast. Their product exceeded the primary eight-week contrast by 10% at 1–4 Hz and by 18% at 13–30 Hz. Ribbon widths in Fig. 8 are proportional to the absolute logarithm of each ratio.

### Statistics

Model results are given as the mean ± SD over realizations of the ratio of electrode medians, or as the median across electrodes of ratios computed from power averaged over realizations, as stated for each analysis. The age association in the recordings was estimated by ordinary least-squares regression of log band power on postmenstrual age across 33 infants, and across 24 infants for the regional analysis. Its 95% intervals are percentiles of bootstrap resamples of infants (1,000 and 2,000 resamples, respectively). Correlations across electrodes are Spearman rank correlations. No hypothesis tests were performed, and intervals were not corrected for multiple comparisons. The model compares three templates, so its variability reflects realizations and electrode positions and not a sample of infants.

## Ethics

The original EEG studies were approved by the NHS Research Ethics Committee and obtained written informed consent from parents.^5,29^ The fetal MRI atlas study was approved by the Boston Children’s Hospital Institutional Review Board and Committee on Clinical Investigation and obtained written informed consent from participants.^28^ The present study used publicly available data and did not recruit participants or acquire new participant EEG recordings or MRI scans.

## Use of AI tools

ChatGPT (OpenAI) and Claude (Anthropic) assisted with code, drafting, literature searches, and consistency checks. The authors are responsible for final verification of the analyses and manuscript.

## Data availability

No new participant EEG recordings or MRI scans were acquired for this study. The preterm and near-term EEG recordings are publicly available from the Open Science Framework at https://doi.org/10.17605/OSF.IO/MW35Y^30^ and https://doi.org/10.17605/OSF.IO/ANXFS.^27^ The cortical templates were derived from the CRL fetal brain atlas,^28^ which is available at http://crl.med.harvard.edu/research/fetal_brain_atlas/.

## Code availability

The code for the simulations, the analyses of the simulated and public EEG data, and the figures will be made publicly available in the UTokyo Repository, the institutional repository of the University of Tokyo, on publication of the peer-reviewed article.

## Acknowledgements

This work was supported by JST PRESTO (grant number JPMJPR23S4 to H.K.), the JSPS KAKENHI Grant-in-Aid for Scientific Research (S) (grant number JP25K24741 to Y.K.), and the JSPS KAKENHI Grant-in-Aid for Scientific Research (B) (grant number JP24K00486 to H.K.).

## Author contributions

H.K. and K.F. conceived and designed the study. H.K., K.F., A.Y., and T.M. developed the simulation code, performed the simulations, and analyzed the data. H.K. and K.F. wrote the manuscript. Y.K. supervised the project, contributed to the interpretation of the results, and revised the manuscript. H.K. and Y.K. acquired funding. H.K. and K.F. contributed equally to this work. All authors discussed the results and approved the final manuscript.

## Competing interests

The authors declare no competing interests.

## Notes

### Competing Interest Statement

The authors have declared no competing interest.

